# Large-effect loci control maturation age through functionally modular and interacting gene regulatory networks in Atlantic salmon

**DOI:** 10.64898/2026.12.01.770596

**Authors:** Xin-Di Huang, Morgane Frapin, Craig R. Primmer, Jukka-Pekka Verta

## Abstract

Theory predicts that loci affecting the same trait may act through distinct regulatory modules, converge on shared pathways, or interact non-additively. How these alternatives vary across tissues and developmental contexts remains unclear. We addressed this question using age at maturity in Atlantic salmon (*Salmo salar*), a key life-history trait strongly associated with two large-effect loci linked to the transcriptional regulators *vgll3* and *six6*. We analysed gonadal transcriptomes from 89 individuals of a single full-sib family carrying homozygous combinations of early (E) and late (L) maturation alleles at both loci and showed a significant association with maturation status. We integrated gene expression, alternative splicing, co-expression, gene regulatory networks (GRNs) and linkage disequilibrium (LD) analyses across immature ovary, immature and mature testis. *six6* genotype associated with more genes than *vgll3* at both expression and the splicing levels, while the two loci were generally associated with distinct molecular functions. Their transcriptional responses overlapped most strongly in immature testis, where late-maturation alleles were associated with shared differentially expressed genes and functions related to cell adhesion, smooth-muscle proliferation, and galectin complexes. This restricted overlap suggests developmentally specific coordination between the loci. GRN inference revealed genotype-dependent regulatory architectures and identified candidate regulators including *runx3*, *znf385b*, and *oxr1*. Differentially expressed and spliced genes were enriched on chromosomes 9 and 25, which harbour *six6* and *vgll3* respectively, while extensive LD across both chromosomes suggested that linked haplotypes containing candidates such as *pigg* and *dnajc15* may contribute to the observed genotype-maturation-age association. Together, our results show that large-effect loci associated with the same trait need not necessarily share a single regulatory program. Instead, their largely distinct molecular effects can converge on shared biological processes during early testis development.

## Introduction

How multiple genetic loci combine their effects to influence the same complex trait is a fundamental question in genetics and evolutionary biology. Theories of complex-trait evolution predict that the relationship between traits and the underlying genes is modular, in which genetic effects are concentrated within groups genes that co-determine trait variation while limiting their pleiotropic effects in unrelated traits (Mezey et al., 2000; Wagner & Zhang, 2011). When multiple large-effect loci contribute to the same trait, their effects may either be mediated by distinct regulatory modules, converge on shared modules, or show varying degrees of functional overlap. Because the phenotypic effects of genetic variants can change across tissues and developmental stages, the extent of this convergence may itself be context-dependent (The GTEx Consortium, 2020). The molecular mechanisms by which naturally segregating large-effect loci may reflect such context-dependent modularity remains poorly understood.

Life history traits, such as survival, growth, age at maturity and reproductive investment, are fitness-related components of organismal phenotype that describe how organisms allocate limited resources among survival, development and reproduction (Flatt & Heyland, 2011; Stearns, 1989, 1992). Understanding the genetic basis of life history traits is challenging because these traits often integrate multiple physiological processes, respond strongly to environmental conditions and have long been considered as highly polygenic (Braendle et al., 2011; Flatt & Heyland, 2011). Nevertheless, an increasing number of studies have identified loci with comparatively large effects on ecologically important life history traits (Barson et al., 2015; Enbody et al., 2023; Linnen et al., 2013; Nokelainen et al., 2022; Pearse et al., 2019; Schluter et al., 2021; Sokolovskis et al., 2023). Such loci provide tractable starting points for testing whether large genetic effects arise through separate modules or through convergence on shared processes.

Atlantic salmon (*Salmo salar*) is a powerful model for investigating the genotype-phenotype map in life history traits. Atlantic salmon displays remarkable diversity in life history strategies, for example, 120 life history strategies were recorded within a single river system over a 40-year period (Erkinaro et al., 2019). Age at maturity is a central component of this variation and reflects trade-offs among growth, survival, and reproduction (Mobley et al., 2021). Selection on earlier maturation can increase the probability of reproducing before death while reducing body size and fecundity at maturity, whereas delayed maturation can increase size and reproductive output but also increases the risk of mortality (Mobley et al., 2021). Genome-wide association studies (GWAS) discovered two large-effect loci, *vestigial-like 3* (*vgll3*) on chromosome 25 and *SIX homeobox 6* (*six6*) on chromosome 9, each carrying alleles associated with early (E) or late (L) maturation (Ayllon et al., 2015; Barson et al., 2015), with *vgll3* explaining up to 39% of the variation in age at maturity. Genetic and molecular studies also support a role for *six6* linked to age at maturity (Ahi et al., 2024; Kurko et al., 2020; Pritchard et al., 2018; Sinclair-Waters et al., 2020), although its association is less consistent among populations and after correction for population structure (Barson et al., 2015).

Both *vgll3* and *six6* encode transcriptional regulators with pleiotropic functions. Genetic variation at *vgll3* associates with age at maturity in males (Åsheim et al., 2023; Debes et al., 2021; Verta et al., 2020) and females (Maamela et al., 2025), body condition (Debes et al., 2021; House et al., 2023), aerobic performance (Prokkola et al., 2022) and behavior (Bangura et al., 2022; Niemelä et al., 2022). At the molecular level, *vgll3* genotype is associated with the prepubertal expression of alternative *vgll3* isoforms (Verta et al., 2020) and influences regulatory processes involving androgen production, TGF-β signaling, and cellular energy expenditure through genotype-dependent interactions with different transcription factors (Verta et al., 2024). In contrast, *six6* encodes a homeobox transcription factor which has been found to associate with the timing of puberty and reproduction in cattle and humans (Cánovas et al., 2014; Perry et al., 2014). In Atlantic salmon, *six6* is found embryonic expression in developing brain and sensory organs, and co-expression with genes involved in hypothalamic–pituitary–gonadal axis signaling and cell-fate regulation is consistent with roles in both sensory development and the neuroendocrine regulation of maturation (Ahi et al., 2024; Kurko et al., 2020; Moustakas-Verho et al., 2020).

Despite increasing molecular characterization of *vgll3* and *six6*, most studies have examined these loci separately (Ahi et al., 2023, 2025; Kjærner-Semb et al., 2018; Kurko et al., 2020; Verta et al., 2020, 2024). This raises an important question: how are the effects of these large-effect loci combined when they contribute to the same complex trait? Expecting trait modularity, loci influencing the same complex trait may converge on a shared pleiotropic regulatory program, act through distinct regulatory modules, or become coordinated only in particular tissues or developmental stages. Gene regulatory networks (GRNs) provide a framework of distinguishing the molecular architecture of trait modularity and its context dependency. GRN reconstruction can be used to distinguish between shared or distinct network components and changes in network structure among tissues or developmental stages (DiFrisco & Jaeger, 2020; Maizels & Briscoe, 2026). The molecular basis of genetic effects on the GRN may involve not only changes in transcript abundance but also alternative splicing, an important layer of regulation during sex determination and gonadal development (Gómez-Redondo et al., 2021; Q. Li et al., 2020; Y. I. Li et al., 2016).

Here, we asked whether transcriptomic effects associated with *vgll3* and *six6* are organized into largely distinct regulatory modules or converge in particular gonadal contexts. To distinguish these alternatives, we compared transcriptomes from immature ovary, immature testis, and mature testis from 89 individuals representing all four homozygous *vgll3*/*six6* genotype combinations in a single full-sib family raised under common-garden conditions. Gene expression and alternative splicing analyses quantified the extent and overlap of the loci associated response, whereas co-expression modules and inferred gene regulatory networks assessed whether these responses involved distinct or shared functions, regulators and predicted targets. We also assessed linkage disequilibrium to determine whether association attributed to the focal loci could reflect broader haplotypic backgrounds. This design allowed us to examine how the relationship between two large-effect loci varies with sex and maturation status. Our results show that multiple large-effect loci contributing to the same complex life-history trait can remain largely associated with distinct regulatory modules while exhibiting coordinated responses in a specific developmental context.

## Materials and Methods

### Fish rearing, genotyping and tissue sampling

Atlantic salmon used in the study were reared under an animal experiment permit granted by the Animal Experiment Board in Finland (ELLA) (permit nr. ESAVI/35841/2020). The cohort used in this study were created by crossing parental individuals from a 1^st^ generation hatchery broodstock originating from the Iijoki population which is maintained at the Natural Resources Institute Finland (Luke) Taivalkoski hatchery in northern Finland. Salmon were selected from broodstock individuals that had earlier been genotyped for 177 SNPs (Aykanat et al., 2016), including markers tightly linked with *vgll3* (chromosome 25) and *six6* (chromosome 9). Unrelated parental individuals heterozygous for both *vgll3* and *six6* (*_vgll3_*EL*_six6_*EL) were used to generate full-sib families including offspring with all possible genotypes (Figure 1A) (Lindeza et al., 2026).

**Figure 1.**
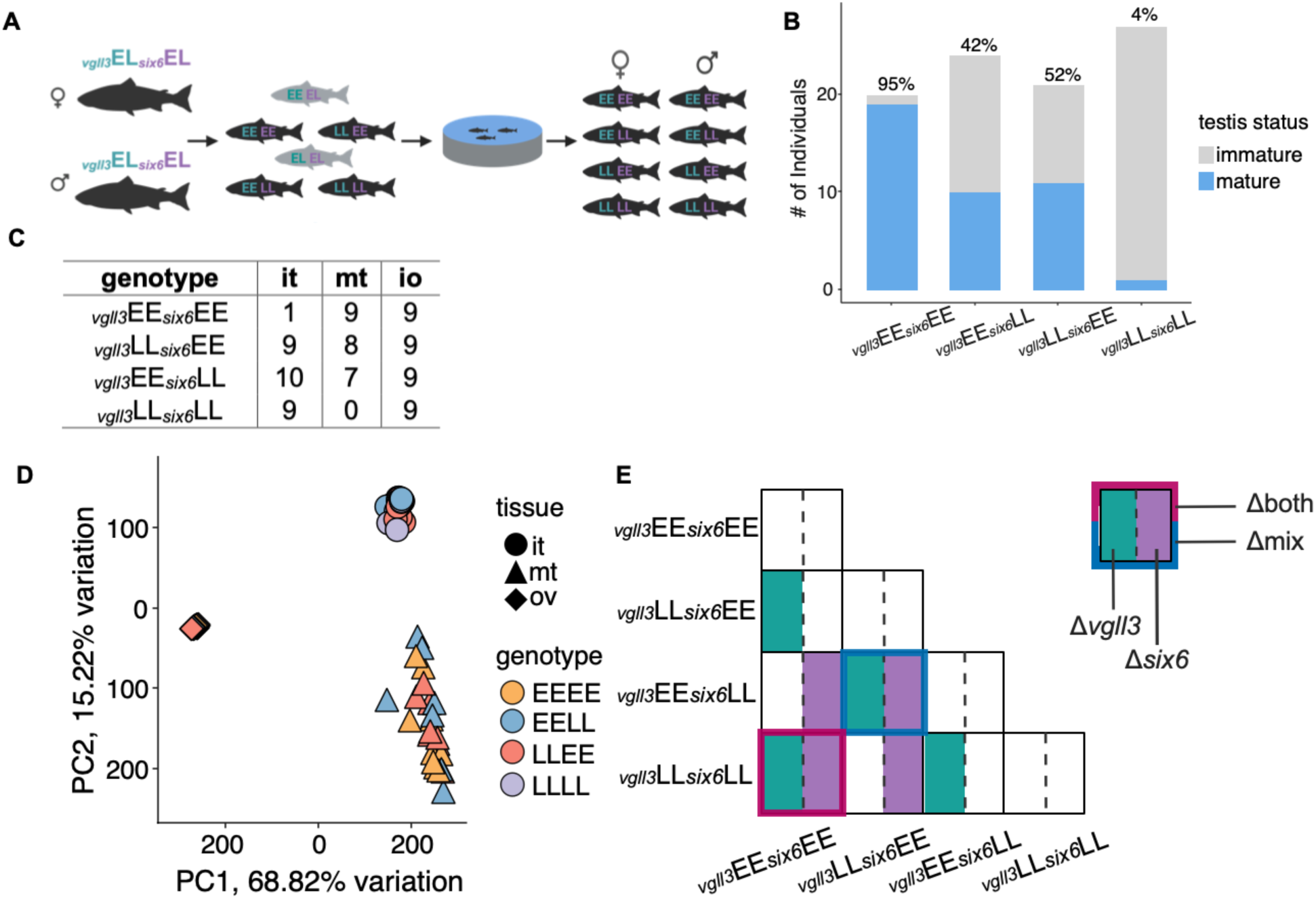
Genotype of the samples and pairwise comparisons within each tissue. (A) Parents heterozygous for both *vgll3* and *six6* were crossed, generating offspring with all combinations of *vgll3* and *six6* genotypes. (B) The stacked bar chart shows the number of the immature (grey) and mature (blue) male individuals for the four genotype combinations with the maturation percentage of each genotype combination listed above each bar. (C) Sample size for each genotype combination across the three gonadal tissues: it: immature testis (n = 29), mt: mature testis (n = 24), io: immature ovary (n=36). (D) PCA performed with a normalized read count matrix of Atlantic salmon gonad RNA-seq datasets with 89 samples. (E) Pairwise genotype comparisons within each tissue are labeled according to whether each comparison is associated with changes in *vgll3* and *six6*, or both loci. Each square presents a comparison. Single-locus contrasts are indicated by filled squares: Δ*vgll3* (green) and Δ*six6* (yellow). Double-locus contrasts are indicated by outlined squares: Δboth (red) and Δmix (blue).

Fertilization was carried out in October 2020, and offspring were reared under controlled conditions at the University of Helsinki research animal facility. Detailed rearing conditions are provided in previous study (Ahi et al., 2024; Lindeza et al., 2026). Briefly, fertilized eggs were incubated in darkness in vertical flow-through incubators in replicated, family-specific compartments, with a water temperature of 7°C until March 2021 and when larval individuals approach the stage of first feeding at this point, they were transferred to family-specific 90cm diameter tanks for the remainder of the experiment and fed size appropriate pellets ad libitum. Conditions during the tank phase followed a typical annual photoperiod corresponding to the latitude of origin (min-max temperature: 8 - 17.7°C, latitude: 61°N). At 10 months after fertilization, fish were individually tagged with passive integrated transponders (PIT-tags) and a fin clip was collected for genotyping. Genotyping of *vgll3* and *six6* SNPs was performed using single locus KASP assays (Prokkola et al., 2022; Sinclair-Waters et al., 2020).

Tissues of individuals for this study were sampled approximately one-year post-fertilization during the spawning season in November 2021. Fish were euthanized using an overdose of buffered tricaine methanesulphonate (MS-222). The maturity status of each individual was determined by visual examination of the gonad status following the criteria described by Verta et al. (2020), all the females were immature, whereby the males were classified as either phenotypically immature (no phenotypic signs of gonad maturation) or mature (large gonads leaking milt). Gonads were flash-frozen in liquid nitrogen and stored at −80 °C until RNA extraction.

### RNA-sequencing

To minimize background variability, all individuals in this study originate from a single full-sib family. This family showed a strong genotype effect associated with maturation in one-year old males and presence of immature and mature individuals in all genotype combinations, comparing to the equivalent crosses in four full-sib families (Figure 1B, Table S1). Before RNA-extraction the mature testis tissues were stripped of most sperm by thawing the testis at room-temperature in phosphate-buffered saline (PBS) for 1 minute then using micro spatulas to squeeze while rolling the tissue on a filter paper until only solid tissue remained. Total RNA was extracted from each sample using a NucleoSpin 96 RNA kit (MACHEREY–NAGEL, Dueren, Germany). RNA-seq libraries were prepared for 89 individuals using Illumina stranded mRNA Preparation Ligation kit (Figure 1C). The libraries were sequenced at the University of Helsinki Institute for Molecular Medicine Finland (FIMM) using an Illumina Novaseq 6000 sequencing platform 100-bp paired-end reads (Huang et al., 2025) (ENA: PRJEB86880).

### Filtering and read alignment

We trimmed adapters and low-quality reads using fastp v0.23.2. (S. Chen et al., 2018) with default parameters and quality assessment of trimmed reads was performed using FastQC. We aligned the reads against the Atlantic salmon reference assembly Ssal_v3.1 with Ensembl annotation release (GCA_905237065.2.gtf) using STAR v2.7.11a (Dobin et al., 2013) with two-pass aligning approach, which allows us to identify novel splice junctions.

### Read count and differential expression analysis

We quantified raw counts for each gene using featureCounts (subread-v2.0.6) (Liao et al., 2014) with parameters (-T 8 −p −a −t exon −g gene_id −s 2) with the merged transcriptomes file to quantify the raw read count for the samples with all annotated loci. We then performed differential expression (DE) analysis with the DESeq2 R package (Love et al., 2014). We pre-filtered reads to keep only genes that had more than three raw counts in at least three samples within at least one tissue, resulting in 72,360 expressed genes. We normalized the raw count data using the default estimateSizeFactors method in DESeq2 to account for differences in sequencing depth. We performed principal component analysis (PCA) based on variance-stabilizing transformation (vst) read counts (Figure1D, S2).

We applied differential expressed (DE) analysis between genotype combinations using pairwise comparisons by tissue in DESeq2. We combined the factors of interest (tissue, *vgll3*, *six6*) into a single factor with all combinations of the original factors. We removed the sample immature testis *_vgll3_*EE*_six6_*EE from this DESeq2 object because this category only has one sample. Then we ran DESeq2 with the design formula: *design = ∼ group* using Wald test, and adjusted p-values using the Benjamini-Hochberg (BH) method to control the false discovery rate (FDR) (Benjamini & Hochberg, 1995). To compare locus-specific and interaction effects, we defined four comparison categories (Figure 1B): Δ*vgll3* represents the comparisons between different *vgll3* genotypes while holding *six6* genotype constant (i.e., *_vgll3_*EE*_six6_*EE vs. *_vgll3_*LL*_six6_*EE and *_vgll3_*EE*_six6_*LL vs. *_vgll3_*LL*_six6_*LL), Δ*six6* represents the comparisons between differing *six6* genotypes while holding *vgll3* genotype constant (i.e., *_vgll3_*EE*_six6_*EE vs. *_vgll3_*EE*_six6_*LL and *_vgll3_*LL*_six6_*EE vs. *_vgll3_*LL*_six6_*LL), these two types of comparisons allow assessment of single-locus effects. The Δmix and Δboth comparisons differ in genotypes at both loci simultaneously (i.e., *_vgll3_*EE*_six6_*LL vs. *_vgll3_*LL*_six6_*EE and *_vgll3_*EE*_six6_*EE vs. *_vgll3_*LL*_six6_*LL), allowing assessment of double-loci effects that capture potential interaction effects.

### Alternative splicing analyses

To increase the number of mRNA isoforms/exons annotation for alternative splicing analysis, a genome-guided assembly (Huang et al., 2025) was constructed using StringTie v2.2.1 (Pertea et al., 2016). We applied two analyses to characterize differential splicing (DS) genes: first, we performed differential exon usage (DEU) analysis with DEXseq (Anders et al., 2012) between genotypes in the same tissue while taking biological replicates into account. We used the python scripts provided with DEXseq to quantify exon-specific read counts for each sample. DEU was estimated per genotype comparison using the following model: ∼ sample + exon + genotype + genotype: exon. Second, we used LeafCutter (Y. I. Li et al., 2018) to perform intron clustering and differential splicing analysis based on differential intron excision (DIE) ratios between genotypes for each tissue (minimum coverage of 20 reads per intron, minimum of five samples supporting an intron, minimum of three samples per genotype supporting an intron). Differential splicing of intron clusters was measured as the “change of percent spliced in” (ΔPSI), this method is independent from the genome annotation.

### Weighted gene co-expression network construction and gene module detection

We constructed signed gene co-expression networks using WGCNA (Langfelder & Horvath, 2008) based on vst-normalized read counts. We separated the data from different tissues into three datasets (Figure S2). We used the biweight midcorrelation since it combines advantages of the Pearson and Spearman correlation, in the WGCNA function bicor (Figure S3-5). We also used an ANOVA model (R function: aov()) to test the difference in module eigengene expression between genotypes.

### Gene regulatory network inference

Because Atlantic salmon transcription factor annotations are incomplete, we first generated salmon-specific TF and cofactor gene sets used as candidate regulators for GRN inference. We obtained full lists of vertebrate TFs and cofactors from AnimalTFDB 4.0 (Shen et al., 2023) and matched them to the Atlantic salmon genome annotation (Ssal_v3.1) using gene symbols. These genes were used as candidate regulators, while all expressed protein-coding genes and lncRNAs were treated as potential regulatory targets.

We performed gene regulatory network (GRN) inference using GENIE3 (Huynh-Thu et al., 2010), a regression-tree based algorithm for inference of regulatory links between genes. We inferred GRNs separately for each tissue between genotypes. To do that, we first extracted the vst expression matrix for each tissue, then we removed the genes with low variance (bottom 25%) as input. In brief, GENIE3 generated random forest weights for each regulator and target gene (including genes and lncRNAs) based on the predictive power of each regulator in determining the expression level for each target gene. We ran GENIE3 independently for each condition using Random Forest regression (1000 trees, K = sqrt) to infer genotype effect on regulator–target relationships (e.g. *_vgll3_*EE vs *_vgll3_*LL among immature testis). The resulting edge weights represent the predictive importance of each regulator in explaining target gene expression and are interpreted as putative regulatory influence rather than direct physical interactions. To focus on high-confidence regulatory interactions, we retained the top 1% of all predictions ranked by weight within each network of GENIE3 weights. Transcription factors were ranked by total regulatory weight to identify candidate regulators. Networks were visualized using igraph (Antonov et al., 2023) with node size proportional to connectivity and edge width proportional to interaction strength.

### Functional gene ontology analysis

For gene functional annotation, we first used R package biomaRt (Durinck et al., 2009) to query the Ensembl database (release 115) (Martin et al., 2023), then combined with novel gene annotation from EggNOG-mapper (Cantalapiedra et al., 2021; Huerta-Cepas et al., 2019) (see detailed description in (Huang et al., 2025)). We mapped the Atlantic salmon gene identifiers to updated annotations. To improve annotation coverage, we retrieved the orthologs with zebrafish and human separately, and retained only high-confidence orthologs (one-to-one, one-to-many). Then we obtained Gene Ontology (GO) terms associated with orthologs from Ensembl. We performed functional enrichment analysis using clusterProfiler package (Yu et al., 2012), by inputting DE genes (fdr < 0.05) generated from different comparisons separately. Only protein-coding and novel protein-coding genes were included. We assessed enrichment using a hypergeometric test with a background set of expressed genes in each tissue, and adjusted p-value with BH. In brief, human annotation provided more detailed enriched GO terms (fdr < 0.05) followed by salmon and zebrafish. Results described are based on the most informative annotations while remaining consistent across species where applicable.

### Chromosomal distribution of DE and DS genes

To assess chromosomal enrichment of DE and DS genes, we first performed a chi-square goodness-of-fit test comparing the observed chromosomal distribution of DE genes to the distribution of all expressed genes tested in DESeq2. To identify specific chromosomes exhibiting significant enrichment, we conducted Fisher’s exact tests for each chromosome. P-values were adjusted for multiple testing using the BH FDR method.

### SNP calling

We called single nucleotide polymorphisms (SNPs) from the genome aligned RNA-seq data using GATK v4.5.0.0 (Van der Auwera et al., 2013) following best practices for RNA-seq variant discovery. First, we added read group information to each BAM file using *AddOrReplaceReadGroups*. Next, we marked and removed duplicate reads using *MarkDuplicates* with default settings. Then we processed splitting reads with N characters in the CIGAR string and trimming overhangs with *SplitNCigarReads*. We performed variant calling for each sample using *HaplotypeCaller* in GVCF mode, which records genotype likelihoods at all sites (*-ERC GVCF*) applying a minimum confidence threshold for variant calling of 20.0 (*--standard-min-confidence-threshold-for-calling 20.0*).

Then we conducted joint genotyping across all samples by chromosome. First, we imported individual GVCF files into a genomic database using *GenomicsDBImport*, specifying chromosome number (*-L ${chr_number}*), next we performed joint genotyping using GenotypeGVCFs to generate a cohort-level VCF file. We extracted SNPs from the raw variant set using *SelectVariants* (*--select-type-to-include SNP*) and applied hard filtering using *VariantFiltration*. We filtered variants based on the following criteria: quality by depth (*QD < 2.0*), Fisher strand bias (*FS > 30.0*), strand odds ratio (*SOR > 3.0*) and cluster-based filtering (*-window 35, −cluster 3*) to remove SNP clusters that may indicate sequencing or alignment artifacts. We retained only variants that passed all filters (*--exclude-filtered*) for downstream analyses.

We further restricted the dataset to biallelic SNPs using bcftools (Danecek et al., 2021) (-m2 −M2 −v snps). To improve genotype quality, we masked low-confidence genotypes using *VariantFiltration* with genotype-level filters (*DP < 3 or GQ < 15*), labeling them as “LowConf”. We then converted these low-confidence genotypes to missing values (./.) using bcftools. We removed SNPs with excessive missing data using VCFtools (Danecek et al., 2011) (--max-missing 0.4), retaining sites present in at least 40% of individuals. We additionally required SNPs to have a Phred-scaled quality score greater than 30. Finally, we used PLINK v1.9 (Chang et al., 2015; Purcell & Chang, n.d.) to calculate linkage disequilibrium (LD) statistics among SNPs.

## Results

### Genotype-specific and interaction effects impact gonadal gene expression

To characterize how the combined large-effect locus genotypes influence gonadal transcriptomes, we analyzed gene expression across 89 individuals from a single full-sib family at their first spawning. We focused on three distinct gonadal states: immature testis (n = 29), mature testis (n = 24), and immature ovary (n = 36) representing 11 groups (Figure 1C, Table S2). Principal component analysis (PCA) of 72,360 expressed genes showed that tissue type was the primary driver of transcriptomic variation, explaining 68.8% of the total variance (PC1) (Figure 1D, Figure S1).

Immature testis showed the strongest expression response among the three tissues, with 864 significant DE genes (FDR < 0.05) across the three comparisons (Fig 2A, Table S3). Δ*six6* comparison (*_vgll3_*LL*_six6_*EE vs. *_vgll3_*LL*_six6_*LL) identified more DE genes than Δ*vgll3* (*_vgll3_*EE*_six6_*LL vs. *_vgll3_*LL*_six6_*LL) (524 versus 308), indicating a stronger effect of *six6* genotype on gene expression in immature testis. Interestingly, the two single-loci comparisons (Δ*six6* and Δ*vgll3*) shared 196 DE genes, corresponding to more overlap than expected by chance (representation factor =1.02, RF >1 indicates more overlap than expected) suggesting a substantial joint effect between *vgll3* and *six6*. Among these shared genes, 193 showed the same direction of expression change from *E* allele to the *L* allele (log2FC < 0, FDR < 0.05), in both comparisons, whereby these genes have higher expression in LL genotypes for both *vgll3* and *six6* (Figure 2D, E). The double-locus comparison of Δmix (*_vgll3_*EE*_six6_*LL vs. *_vgll3_*LL*_six6_*EE), which captures potential interactions between *vgll3* and *six6*, identified 418 DE genes, including 229 were unique to this specific comparison, suggesting interaction-specific effects that cannot be attributed to either locus alone. Meanwhile, some DE genes overlapped between Δmix and Δ*six6* indicating these genes are primarily affected by *six6* regardless of *vgll3* background and were designated as *six6*-dependent DE genes (135). Correspondingly, we classified 53 *vgll3*-dependent DE genes.

**Figure 2.**
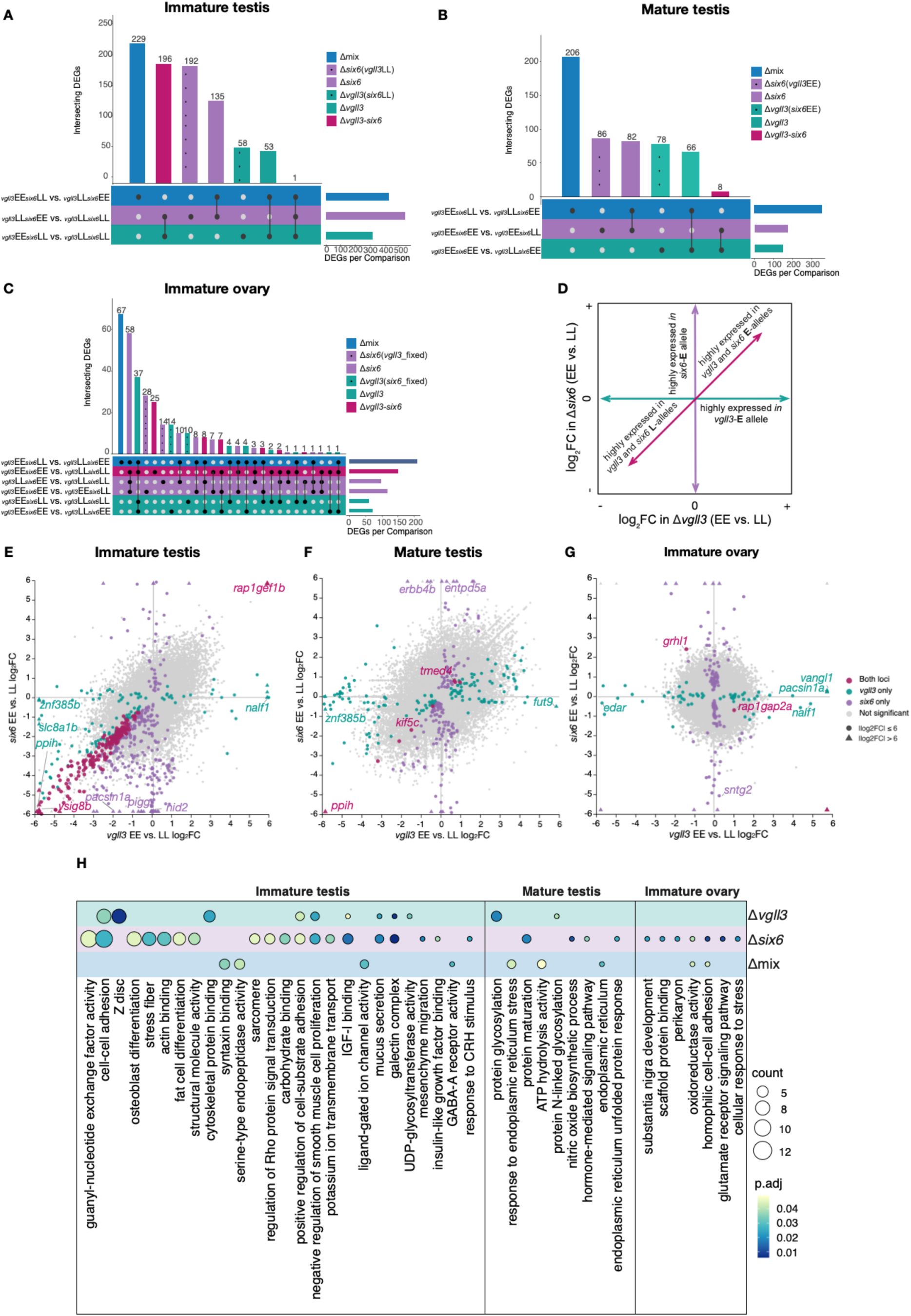
The effect of combinations of large-effect loci genotypes on gonadal gene expression. A-C showing the distribution of differentially expressed (DE) genes across pairwise comparisons in three tissues. (A) UpSet plot showing the intersections of DE genes across three comparisons in immature testis. The bottom-right histogram shows the total number of DE genes identified in each comparison, while the bottom-left panel shows the number of DE genes unique to each intersection combination. The top bar plot shows the size of each intersection among the DE gene sets. When genes are shared between single-locus and double-locus comparisons, priority is given to the single-locus effect for coloring and assignment. (B) UpSet plot showing the intersections of DE genes across three comparisons in mature testis. (C) UpSet plot showing the intersections of DE genes across six comparisons in immature ovary. D-G showing the single-locus effects differ between gonadal tissues. (D) Schematic illustrating gene expression changes from two single-locus comparisons: log2 fold-change (FC) in *vgll3*EE vs. *vgll3*LL genotypes (x-axis) and *six6*EE vs. *six6*LL genotypes (y-axis). Differentially expressed (DE) genes significant in both *vgll3* and *six6* comparisons are shown in red, those significant only in *vgll3* in turquoise, and those significant only in *six6* in yellow. Genes located along the diagonal indicate concordant genotype effects in both loci. (E) Scatter plot of gene expression changes from the two single-locus comparisons in immature testis. (F) Scatter plot of gene expression changes from the two single-locus comparisons in mature testis. (G) Scatter plot of gene expression changes from the two single-locus comparisons in immature ovary. (H) Gene Ontology (GO) enrichment results across pairwise group comparisons across three tissues. Dot color represents the significance of enrichment, and dot size represents the number of DE genes assigned to each GO term.

Mature testis contained 526 DE genes across the three comparisons (Figure 2B, Table S3). Δmix obtained the largest number of DE genes (354) including 206 DE genes not detected in either single-locus comparison. Consistent with results from immature testis, we identified more *six6*-dependent DE genes (n = 82) then *vgll3*-dependent DE genes (n = 66). In contrast to the immature testis comparison, only eight DE genes were shared between the single-locus comparisons (Δ*vgll3* and Δ*six6*), while most of them were more highly expressed in LL genotypes (Figure 2F).

In immature ovaries, the balanced sample size of all genotypes allowed six comparisons, providing a more comprehensive view of genotype effects. Across all comparisons, we identified 322 significant DE genes, representing the lowest number among the three tissues (Figure 2C Table S3). The double-loci comparisons Δmix and Δboth identified more DE genes (*_vgll3_*EE*_six6_*EE vs. *_vgll3_*LL*_six6_*LL) (209 and 150, respectively) than the single-locus comparisons (Δ*six6* or Δ*vgll3*). Same as testes, Δ*six6* identified more DE genes than Δ*vgll3* (156 vs. 95). The Δmix contained the largest subset of unique DE genes (67) suggesting strong interaction effects, which were consistent with those observed in testes. There were only three genes shared in the single-locus comparisons including *rap1gap2a* and *grhl1* (Figure 2G).

To characterize the functional implications of transcriptomic variation, we performed GO enrichment analysis across 12 comparisons (FDR < 0.05). In immature testis, the functional enrichment revealed both shared and locus-specific effects of the large-effect loci (Figure 2H, Table S4). We found that both large-effect loci (Δ*six6* and Δ*vgll3*) were associated with the same biological terms including galectin complex, mucus secretion, and cell-cell adhesion, while *six6* genotype was associated with a larger number of enriched terms compared to *vgll3*, indicating more widespread functional effects across biological pathways. DE genes from Δ*vgll3* were associated with GO terms related to z disc and cytoskeletal protein binding, while DE genes from Δ*six6* were specifically associated fat cell differentiation, cellular response to corticotropin-releasing hormone (CRH) stimulus, and regulation of Rho protein signal transduction. Interaction-specific DE genes (Δmix) were enriched for nitric oxide biosynthetic process and syntaxin binding. In contrast, mature testis and immature ovary showed fewer enriched GO terms overall and no overlap in enriched functions between *vgll3* and *six6* genotype comparisons.

### Alternative splicing reveals genotype-dependent regulation independent of gene expression

We hypothesized that alternative splicing contributes to the genotype-dependent effects of *vgll3* and *six6* on age at maturity by modulating isoform expression in gonadal tissues. To test this, we characterized alternative splicing across genotype comparisons within each tissue using two approaches: differential exon usage (DEU) and differential intron excision (DIE).

Genotype-associated splicing was most extensive in immature gonads (FDR < 0.1; Figure 3, Figure S2; Table S5). Across genotype comparisons, 657 and 639 unique genes showed DEU in immature testis and ovary, respectively, compared with 121 in mature testis, DIE showed a similar tissue contrast, with 296 genes in immature testis, 589 in immature ovary and 125 in mature testis. These results suggest reduced alternative splicing complexity in mature gonadal tissue. In contrast, immature ovary displayed surprisingly high splicing complexity despite having fewer differentially expressed genes in previous expression analyses.

**Figure 3.**
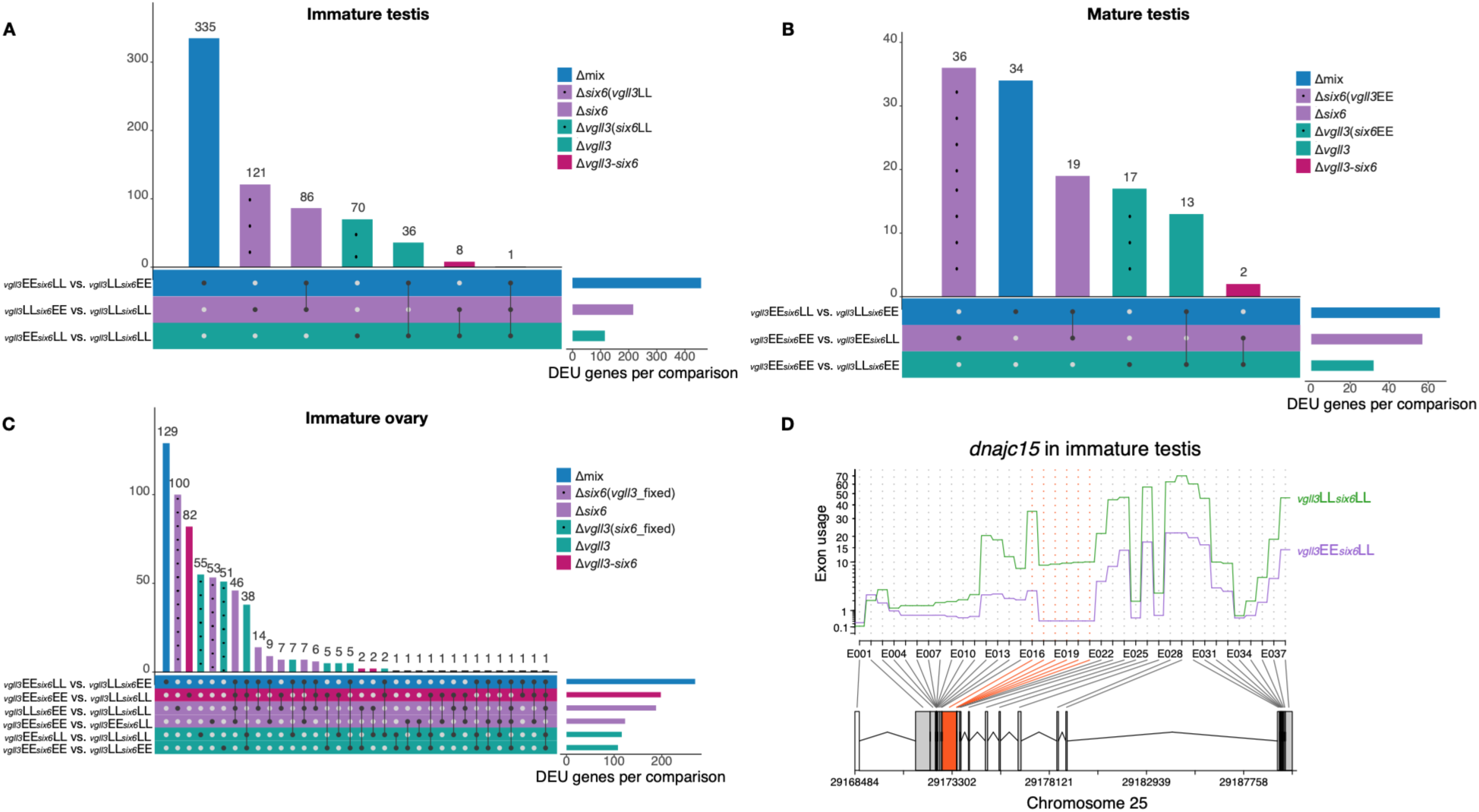
Differential spliced genes based on differential exon usage (DEU) between genotypes across tissues. (A) UpSet plot showing the overlap of differentially spliced (DS) genes among genotype comparisons in immature testis. (B) UpSet plot showing the overlap of DS genes among genotype comparisons in mature testis. (C) UpSet plot showing the overlap of DS genes among genotype comparisons in immature ovary. (D) Gene model showing alternative splicing of *dnajc15* in immature testis, with differential exon usage between *vgll3* genotypes. Expression at each exon, corrected for overall gene expression (exon usage), is shown for two genotype combinations in immature testis. Differentially spliced exons (FDR < 0.1) are highlighted in orange.

Overall patterns of alternative splicing were generally similar to those observed for gene expression across tissues. In single-locus comparisons, Δ*six6* affected more differentially spliced (DS) genes compared to Δ*vgll3* (Figure 2, Table S5). In double-loci comparisons, Δmix revealed a strong interaction effect between *vgll3* and *six6*, suggesting that combined genotypes influence isoform usage beyond single-locus effects. Despite widespread splicing difference, only 21 genes showed both significant DEU and DIE (Figure S2, Table S6). These included *insra* from Δ*vgll3, fam49al* and *mmp15b* from Δ*six6* in immature testis, *pik3c2g* from Δ*vgll3* and *akr1a1b* from Δ*six6* and *srsf3* from Δboth in immature ovary.

To assess the relationship between alternative splicing and gene expression, we investigated the overlap between DS and DE genes (Table S4, S5). Most DS genes were not differentially expressed: only 5.4% (69/1272) of DEU genes, including 58 protein coding genes, nine lncRNAs and two novel protein coding genes. Among these genes, 60 were tissue specific, i.e., *dnajc15* in immature testis (Figure 3D). Eight DEU genes with DE were from two tissues, for example *nr1l2* and *grik4* from Δ*vgll3* and Δ*six6* in both immature testis and ovary separately, and one appeared in all three tissues (lncRNA, ENSSSAG00000090907). Meanwhile less than 1% (7/928) of DIE genes were also identified as DE genes (Table S7) all of them were protein coding genes. Four DIE genes with DE were from Δ*six6* in immature testis, including *smdt1b*. This limited overlap suggests that genotype-dependent regulation of alternative splicing occurs largely independently of changes in overall gene expression. The difference in overlap between DEU and DIE with DE may partly reflect technical dependencies, as both DEU and DE analyses were based on read counts assigned to annotated features, while DIE were junction-based approach. Overall, these results demonstrate that *vgll3* and *six6* genotypes influence not only gene expression but also alternative splicing, and that these regulatory effects occur largely independently of changes in gene expression.

We performed GO enrichment for DS genes and we found significant terms only in mature testis and immature ovary (FDR < 0.05) (Table S8). We found in mature testis the Δ*vgll3* DEU genes enriched for NEDD8 transferase activity, while Δ*six6* DEU genes were associated with lipopolysaccharide-mediated signaling pathway. In immature ovary, Δ*vgll3* DIE genes were enriched for protein folding and proteasomal ubiquitin-dependent protein catabolic process.

### Genotype-specific co-expression modules

As both *vgll3* and *six6* encode transcriptional regulators, their genotypes may influence expression correlation patterns among genes. To characterize genotype-dependent co-expression, including potential lncRNA associated regulation, we constructed gene-lncRNA co-expression networks for each tissue separately using WGCNA (Figure S3). We identified 11 co-expression modules significantly correlated with specific genotypes (FDR < 0.05), including three modules associated with *vgll3* genotypes and eight associated with *six6.* These modules contained 1,979 loci including 1,309 protein-coding genes, 82 newly characterized protein-coding genes, 305 lncRNAs, and 125 lincRNAs (Table S9). Six of the six6-associated modules showed higher eigengene expression in *six6*-LL genotypes, including 1,170 loci.

In immature testis, WGCNA identified 37 co-expression modules, six of which were genotype-associated (Figure S4 and S5). Genotype associations in two modules were supported by both bicor and ANOVA tests. The only *vgll3*-specific module (darkred, n = 59) exhibited higher eigengene expression in *vgll3*-LL individuals (bicor: FDR = 1.0e-05, r = −0.82; ANOVA: FDR = 1.7e-08) (Figure 4A). A *six6*-specific module (salmon, n = 141) displayed higher expression in *six6*-EE individuals (bicor: FDR = 0.02, r = −0.61; ANOVA: FDR = 0.008) (Figure 4B), associated with ligand gated ion channel activity (Figure 4H). In contrast, four additional *six6*-specific modules (green, n = 733; grey60, n = 68; darkorange, n = 41; paleturquoise, n = 35) displayed higher eigengene expression in *six6*-LL individuals (Figure S4, S5), and were enriched for functions including axon guidance, monoatomic ion transport, cytoskeletal motor activity and actin filament (Figure 4H, Table S10).

**Figure 4.**
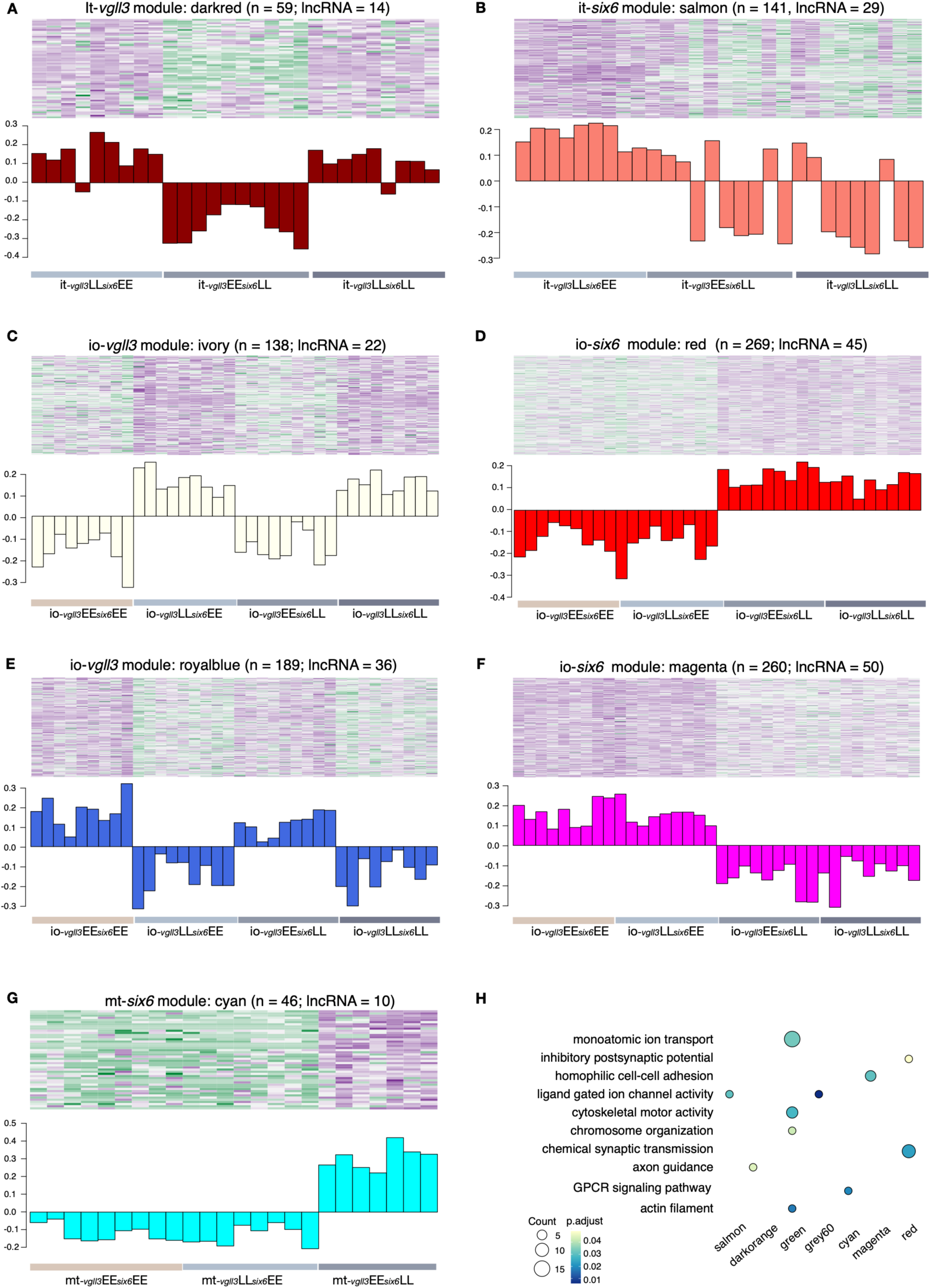
Genotype-specific gene co-expression modules across gonadal tissues. For panels A–G, heatmaps display scaled expression values of genes within each module across samples, with rows representing genes and columns representing individuals. Bar plots below each heatmap show module eigengene expression across samples, it = immature testis, io = immature ovary, mt = mature testis. (A) Immature testis *vgll3*-associated module (darkred) showing higher eigengene expression in *vgll3*-LL individuals. (B) Immature testis *six6*-associated module (salmon) showing higher eigengene expression in *six6*-EE individuals. (C) Immature ovary *vgll3*-associated module (ivory) showing higher eigengene expression in *vgll3*-LL individuals. (D) Immature ovary *six6*-associated module (red) showing higher eigengene expression in *six6*-LL individuals. (E) Immature ovary *vgll3*-associated module (royalblue) showing higher eigengene expression in *vgll3*-EE individuals. (F) Immature ovary *six6*-associated module (magenta) showing higher eigengene expression in *six6*-EE individuals. (G) Mature testis *six6*-associated module (cyan) showing higher eigengene expression in *six6*-LL individuals. (H) Gene Ontology (GO) enrichment results across genotype-specific gene co-expression modules.

In immature ovary, we identified 64 modules of which four showed significant genotype associations (Figure 4C-F, Figure S6, S7). Two modules were associated with *vgll3* genotypes (ivory and royalblue) and two with *six6* genotypes (red and magenta). All four modules displayed clear genotype-specific expression patterns and strong chromosomal enrichment. The *vgll3*-associated modules were enriched for chromosome 25 genes, with all top hub genes located on chr25. Similarly, the *six6*-associated modules were enriched for chromosome 9 genes. The magenta module (*six6*-EE) was associated with homophilic cell-cell adhesion, whereas the red module (*six6*-LL) was associated with chemical synaptic transmission and inhibitory postsynaptic potential (Figure 4H, Table S10).

In mature testis, WGCNA identified 16 modules (Figure S8), but only a single module was associated with the genotype (cyan, n = 46; Figure 4G, S8). This module exhibited higher eigengene expression in *six6*-LL individuals. The genes in cyan module were associated with the GPCR signaling pathway via cAMP (Figure 4H, Table S10).

Across the 11 genotype-associated modules, we found 39 genes that were present in at least two genotype-specific modules (Table S11), including ten lncRNAs and suggesting conserved genotype-specific regulation across tissue. There were ten lncRNAs, 24 protein-coding genes, and four features identified from intergenic regions in our study (Huang et al., 2025), three were previous uncharacterized coding gene and one was lincRNA, suggesting the important role of the genes and lncRNA engaged from intergenic regions. Immature testis and ovary shared most genotype-dependent co-expressed genes such as *edar* and *dnajc15* in *vgll3*-LL modules, and *entpd5a* and *abcc5* in *six6*-EE modules, *rbm10* and *hebp2* in *six6*-LL modules. Three genes were shared among *six6*-LL modules in three gonad tissues, including *efnb1*, a lncRNA and a newly characterized gene.

### Genotype-specific regulatory network rewiring

To investigate how *vgll3* and *six6* genotypes reshape transcriptional regulation, we inferred gene regulatory networks (GRNs) using GENIE3, a random forest-based method that predicts regulatory relationships between transcription factors (TFs), cofactors, mRNAs, and lncRNAs. To capture context dependence, we constructed tissue- and genotype-specific networks for each gonadal tissue and retained the top 1% highest-confidence interactions (ranked by edge weight), resulting in ∼1.9–2.3 million edges per comparison, where random forest (RF) weights represent the relative contribution of each regulator in predicting target gene expression (Figure 5A, Figure S9). The resulting GRNs included TF–mRNA and TF–lncRNA interactions, highlighting potential roles of lncRNAs within genotype-specific regulatory programs (Figure 5B). Across tissues, GRNs showed strong genotype-dependent architectures. We defined genotype-specific candidate regulators as the top 30 regulators showing largest differences in total regulatory weight between genotypes (i.e., ranked |log2 fold change| in summed edge weights), indicating substantial rewiring of regulatory influence between EE and LL genotypes (Table S12).

**Figure 5.**
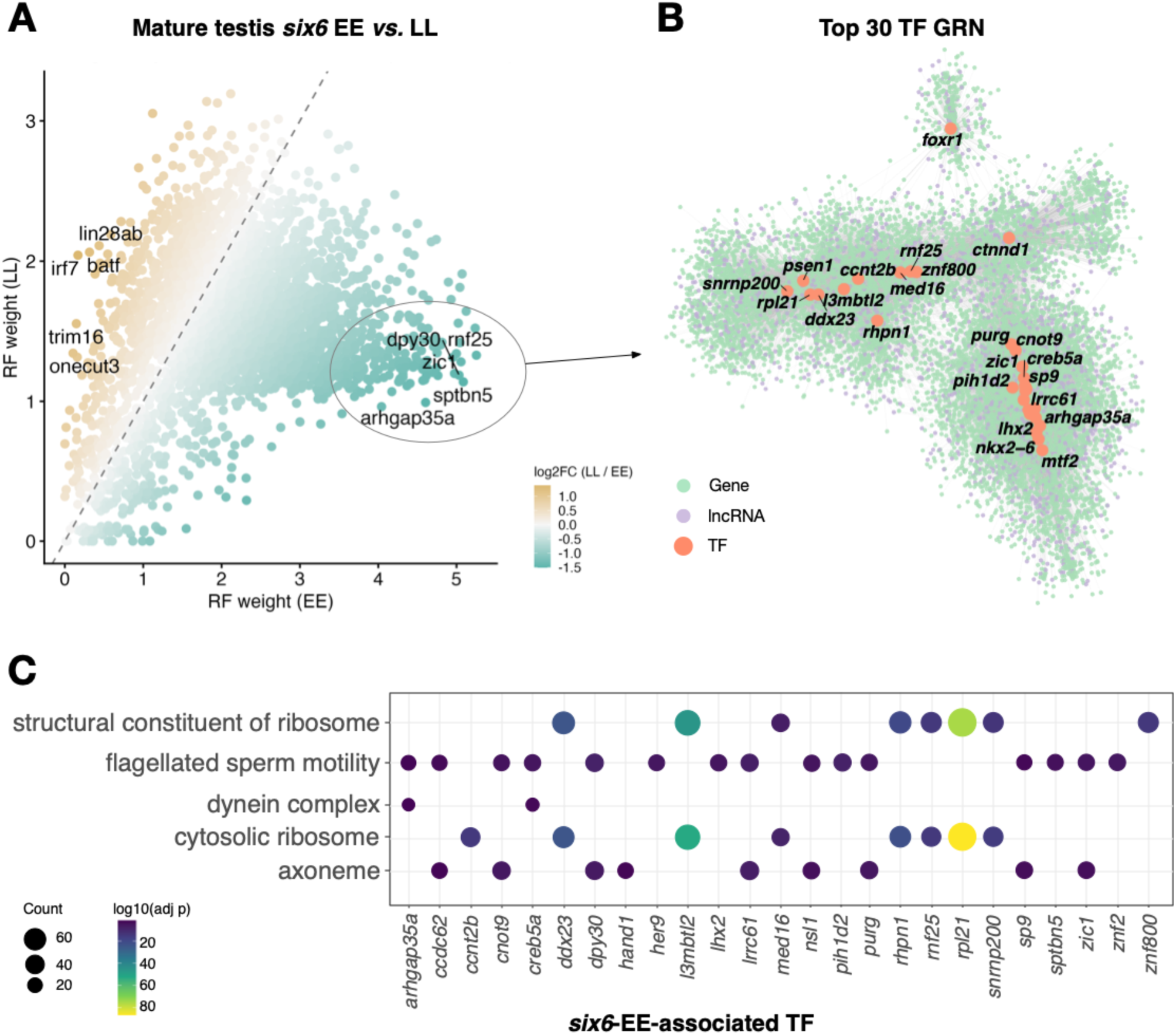
An example illustrating the identification of a context-dependent gene regulatory networks (GRNs), shown here showing for mature testis *six6* dependent GRN. (A) Random forest (RF) weight for transcription factors (TFs) in the different *six6* genotypes in mature testis. Colours indicate whether those TFs are in the weight difference based on log2 fold change (log2FC, LL/EE) in total outgoing edge weight. Green indicates higher regulatory weight in EE genotypes, and yellow indicates higher regulatory weight in LL genotypes. The five TFs showing the largest positive and negative fold changes in each comparison are labeled. (B) GRN constructed with top 30 TFs with largest fold changes of interactions and predicted target genes and lncRNAs in *six6*-EE specific, green dot represents gene, purple dot represents lncRNA and orange dot represents TF. (C) GO enrichment terms of predicted target genes of top 30 *six6*-EE specific TFs.

Comparison between genotype-specific networks revealed extensive regulatory rewiring, including shared regulators, genotype-specific regulators, and divergent roles of TF paralogs. While most candidate regulators were context-specific, a subset of candidate regulators were consistently identified as being coordinated with specific genotypes across tissues, specifically, *vgll3-*LL with *znf385b* and *slc45a3*, *vgll3-*EE with *runx3*, and *grip2a*, and *six6-*LL with *oxr1* (Table S12). The transcription factor *znf385b* (ENSSSAG00000064001, chromosome 25) emerged as a common core regulator in *vgll3-*LL genotypes across all three tissues, with particularly large differences in regulatory strength in testis (Figure S9). In contrast, *runx3* (ENSSSAG00000003444) showed higher regulatory activity in *vgll3-*EE compared to *vgll3*-LL in both immature testis and ovary. These putative GRNs indicated conserved genotype-dependent regulation across tissues. In other cases, TF paralogs displayed coordinated regulatory patterns. For example, two copies of *rap1b* (ENSSSAG00000082352 on chromosome 17 and ENSSSAG00000108948 on chromosome 7) regulated more targets in *vgll3*-LL than *vgll3*-EE in immature testis. In contrast, some TF paralogs exhibited tissue-specific divergence. Two copies of *zic3* (ENSSSAG00000107913 and ENSSSAG00000116557) acted as condition-specific regulators in different tissues, representing *six6*-LL–specific regulation in immature testis and *vgll3*-EE–specific regulation in mature testis, respectively.

Functional enrichment of predicted targets revealed genotype-dependent regulatory programs (Table S13). For example, in immature testis, *vgll3*-EE candidate regulators primarily targeted genes enriched for cytoplasmic translation. In contrast, *vgll3*-LL candidate regulators, including *lpxn*, *myo1f*, *itgb2*, *nf1a*, and *spi1b*, shared regulatory targets enriched for MAPK cascade signaling. For *six6*-LL candidate regulators (e.g. *spen, hdac4, brwd1*) regulating target genes enriched in sperm ejaculation.

In mature testis, EE-specific regulatory networks were enriched for several sperm-related functions. In *six6*-EE genotype-specific regulators included *her9*, associated with sperm axoneme assembly, and *arhgap35a*, *ddx23*, and *dpy30*, associated with flagellated sperm motility (Figure 5C). Meanwhile predicted targets in the *vgll3*-EE network were enriched for sperm axoneme assembly and flagellated sperm motility. Regulators associated with these functions included *dzip1l* for sperm axoneme assembly and *hand1*, *dpy30*, and *cnot9* for flagellated sperm motility (Table S13).

### DE and DS genes are enriched on the chromosomes carrying age-at-maturity loci

From previous expression analysis, both DE genes and DS genes showed non-random chromosomal distributions (Figure 6A). After multiple-testing correction, DE genes were enriched 3.2-fold on chromosome 9 (odds ratio = 3.6, FDR = 1.2e-54), and 3.7-fold on chromosome 25 (odds ratio = 4.1, FDR = 3.0e-29) (Table S14). In total, 247 DE genes were located on chromosome 9 and 105 on chromosome 25, corresponding to approximately 5% and 6% of genes on those chromosomes respectively. Moreover, this pattern reflected locus-specific effect, we found that DE genes associated with Δ*vgll3* were enriched on chromosome 25, whereas Δ*six6* DE genes were enriched on chromosome 9 across gonadal states (Figure 6A). In contrast, DE genes identified from double-loci comparisons (Δmix and Δboth) were distributed broadly across all chromosomes, indicating genome-wide transcriptional effects arising from interaction between two large-effect loci. The DS genes based on DEU showed enrichment on the same two chromosomes (Table S15). DS were enriched 3.6-fold on chromosome 9 (odds ratio = 4.2, FDR = 6.0e-63) and 4.9-fold on chromosome 25 (odds ratio =5.3, FDR = 1.7e-40), meanwhile reflecting locus-specific effect.

**Figure 6.**
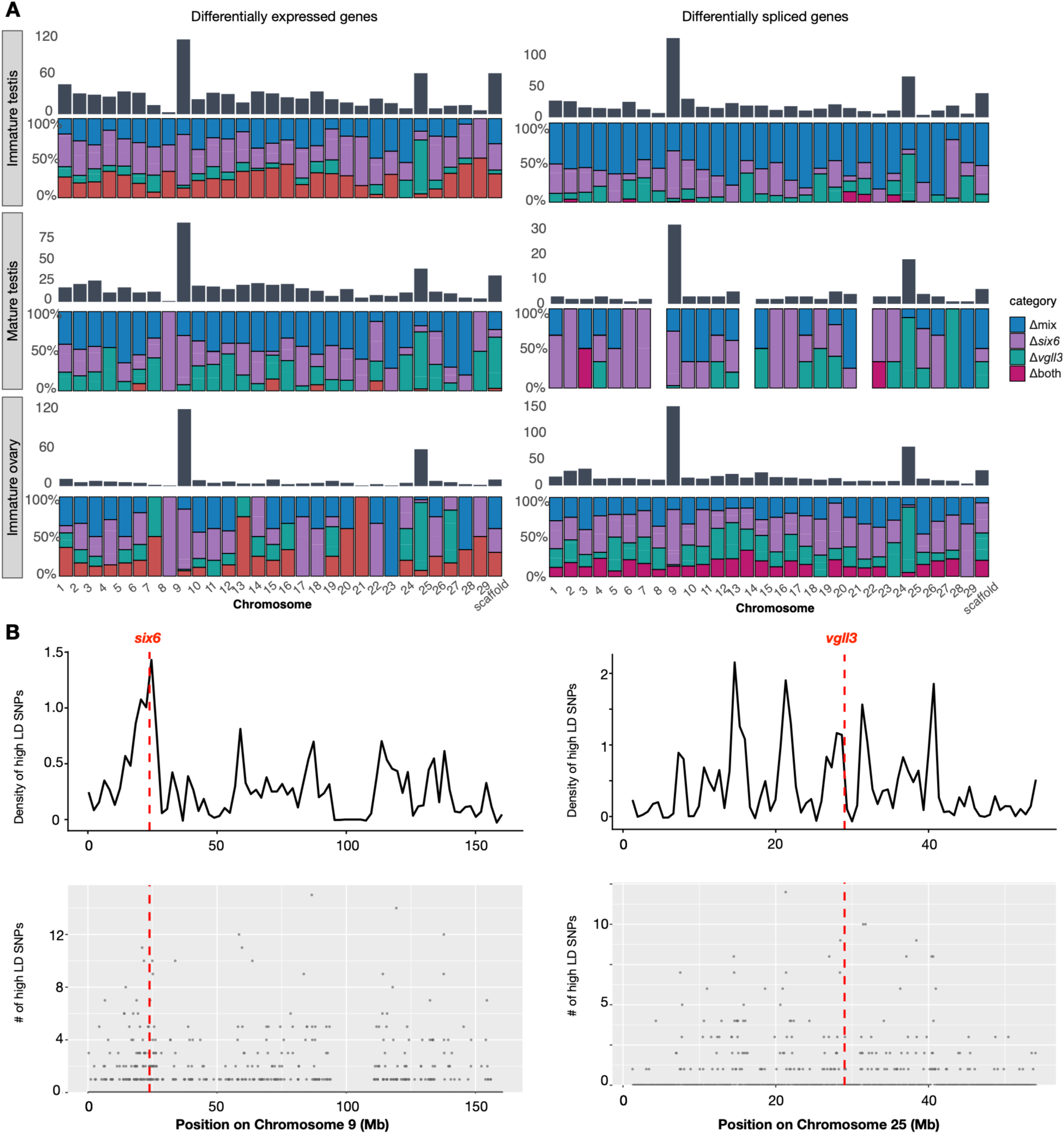
Chromosomal distribution of genotype-associated transcriptomic differences and linkage disequilibrium associated with *six6* and *vgll3*. (A) Chromosomal distributions of differentially expressed and differentially spliced genes across genotype contrasts in three tissues. Bar charts show the total numbers of DE and DS genes on each chromosome, and stacked bar charts show the proportions contributed by each genotype contrast. (B) SNPs in high linkage disequilibrium (LD; r² ≥ 0.8) with the focal SNPs on chromosomes 9 and 25. Left, chromosome 9 surrounding *six6*: the top panel shows the density of SNPs in high LD with the focal *six6* SNP, and the bottom panel shows the number of SNPs in high LD with the focal *six6* SNP. Right, chromosome 25 surrounding *vgll3*: the top panel shows the density of SNPs in high LD with the focal *vgll3* SNP, and the bottom panel shows the number of SNPs in high LD with the focal *vgll3* SNP. Red dashed lines indicate the positions of the *six6* and *vgll3* loci.

To test whether chromosome-level enrichment was driven by the linkage with the large-effect locus genotypes, we identified SNPs in high linkage disequilibrium (LD; r² ≥ 0.8) with *vgll3* and *six6* variants from the RNA-seq data. We detected 439 SNPs on chromosome 25 with high LD with the *vgll3* SNP (25: 29,007,451), and 899 SNPs on chr9 with high LD with the *six6* SNP (9: 23,855,462) (Figure 6B, Figure S10, S11). As expected, no high-LD relationships were observed between SNPs on chromosome 25 and the *six6* locus, or between SNPs on chromosome 9 and the *vgll3* locus. The high-LD SNPs were assigned to 225 genes on chromosome 25 and 472 genes on chromosome 9, representing 13.2% and 9.7% of genes on those chromosomes, respectively. We classified these genes as large-effect locus-linked genes (Table S16). The high-LD SNPs were widely distributed across both chromosomes (Figure 6B), suggesting long-range linkage disequilibrium in chromosomes 9 and 25 in the full-sib family material of this study.

Among these large-effect locus-linked genes, 11.6% of the *six6*-linked genes (55/472) and 10.2% of the *vgll3*-linked genes (23/225) were identified as DE genes (Table S17). Together, the genes with high LD SNP with large-effect loci explained approximately 20% of the DE genes on chromosome 9 and 25. More than half of the *vgll3*-linked DE genes were DE in at least two tissues, and 16% of the *six6*-linked DE genes were DE in at least two tissues. Several large-effect locus-linked genes showed consistent genotype-dependent expression across tissues, for example, *rab9a* and *cckbr* were consistently highly expressed in *vgll3*-LL, compared to *vgll3*-EE, across three tissues, whereas *alg11* was highly expressed in *vgll3*-EE and *dsel* and a lncRNA (ENSSSAG00000104396) were both highly expressed in *six6*-EE across all tissues, while *gnpnat1* was highly expressed in immature and mature testis.

We further examined overlap between large-effect locus-linked genes with DEU genes and identified 106 and 61 DEU genes that were in high LD with the large-effect loci in chromosomes 9 and 25 (Table S18). These correspond to 44.7% and 54.0% of chromosome-enriched DEU genes, suggesting that LD explains a larger proportion of alternative splicing differences than gene expression differences. In contrast, no overlap was observed for differential intron excision (DIE) genes and large-effect locus-linked genes.

Previous GWAS identified additional 30 candidate age-at-maturity genes on chromosome 9 and 25 (Barson et al., 2015; Sinclair-Waters et al., 2020). Nine were in high LD with either *six6* or *vgll3* in our dataset, and six showed transcriptomic signatures associated with genotype, including DE, DS, or membership in genotype-specific co-expression modules (Table 1). For example, *pigg* and *tmem120a* were identified in *six6*-dependent DE, DS and co-expression modules in both ovary and testis, whereas *dnajc15* was identified in *vgll3*-dependent DE, DS and co-expression modules in immature testis and ovary, indicating promising candidate genes.

**Table 1.** Integration of candidate age-at-maturity genes identified by Barson et al. (2015) and Sinclair-Waters et al. (2020) with linkage disequilibrium and genotype-associated transcriptomic signatures. it = immature testis, io = immature ovary, mt = mature testis.

| Chr | age at maturity loci | gene ID | LD | DE | DS | WGCNA |
|---|---|---|---|---|---|---|
| 9 | *ocrl* | ENSSSAG00000007081 |  |  | it |  |
| 9 | *pigg* | ENSSSAG00000015779 |  | it, mt, io | it | io-red, mt cyan |
| 9 | *tmem120a* | ENSSSAG00000047297 |  | it, mt, io | mt |  |
| 25 | *si:ch73-390b10.2* | ENSSSAG00000065376 | √ |  | io |  |
| 25 | *gulp1a* | ENSSSAG00000036618 |  | io | it |  |
| 25 | *rnd3b* | ENSSSAG00000113399 |  |  |  | io-magenta |
| 25 | *dnajc15* | ENSSSAG00000090666 | √ | it,io | it | it-darkred, io-ivory |

## Discussion

When multiple large-effect loci contribute to the same complex trait, they may act through shared pleiotropic programs, affect distinct regulatory modules, or interact non-additively depending on the genetic and developmental context (Mackay, 2014; Mackay & Anholt, 2024). This question is relevant to life-history traits, which are closely associated with fitness and show greater epistatic contributions to trait divergence than morphological traits (Burch et al., 2024). Here, we asked whether *vgll3* and *six6*, two large-effect loci associated with age at maturity, influence the gonadal transcriptome through shared or distinct regulatory processes and whether their relationship differs among gonadal states. Across multiple layers of transcriptomic regulation, the two loci were associated with distinct molecular functions and regulatory networks, while *six6* exerted broader transcriptomic effects than *vgll3*. However, their effects were not completely separate: late-maturation alleles showed coordinated regulation in immature testis, particularly through processes involving cell adhesion, smooth-muscle proliferation, and galectin complexes. We further identified genotype-dependent regulatory architectures and candidate regulators, including *runx3*, *znf385b*, and *oxr1*. Extensive linkage disequilibrium across chromosomes 9 and 25 further suggested that the effects attributed to *six6* and *vgll3* may partly reflect broader haplotypic backgrounds containing additional regulatory variants and candidate genes. These findings support a model in which large-effect loci associated with the same trait act through largely separate regulatory processes that converge on shared biological processes only in a specific developmental context.

### Modular effects with context-specific coordination

The greater numbers of gene expression, alternative splicing, and co-expression associations with *six6* suggests its gonadal effects are distributed across a broader set of molecular processes than those associated with *vgll3*. This broad influence may align with the role of *six6* as a transcription factor in the hypothalamic-pituitary-gonadal (HPG) axis, which integrates stimuli to initiate the maturation program (Mobley et al., 2021; Taranger et al., 2010). A similar pattern was previously suggested in a targeted expression study, where *six6* was suggested to have a broad role in the HPG neuroendocrine and cell fate commitment regulation (Kurko et al., 2020). In immature testis *six6*-associated DE genes were enriched for fat-cell differentiation, cellular responses to corticotropin-releasing hormone (CRH), and Rho-protein signaling. The enrichment for fat-cell differentiation may reflect genotype-associated regulation of lipid metabolism and cell-fate commitment rather than adipocyte formation in the testis. CRH can locally inhibit testosterone production by Leydig cells, whereas Rho-family GTPases regulate Sertoli–germ-cell junctions, germ-cell movement, and cell division (Adly & Hussein, 2010; Freeman et al., 2002; Mastorakos et al., 1993; Zhang et al., 2010). Together, these findings suggest that *six6* may influence metabolic, endocrine, and cellular processes associated with testis development in Atlantic salmon, consistent with its proposed roles in adipogenesis, reproductive development, and HPG-axis regulation (Kurko et al., 2020; Moustakas-Verho et al., 2020). By contrast, *vgll3*-associated DE genes in immature testis were enriched for Z-disc and cytoskeletal protein-binding functions. The broader cytoskeletal enrichment is consistent with previously reported associations of *vgll3* variation with cytoskeletal organization, cell adhesion, and motility during pubertal cell development in male salmon (Verta et al., 2024).

Although *vgll3* and *six6* largely influenced distinct regulatory programs, their effects showed greater coordination in immature testis carrying the L alleles at both loci, with more overlapping DE genes and biological functions than in mature testis or immature ovary. Such context-specific coordination suggests that the combined effects of *vgll3* and *six6* may be temporally restricted and important during the early phases of testis maturation. Shared DE genes were enriched for cell–cell adhesion and galectin-related processes. Cell adhesion has previously been linked to *vgll3*-dependent regulation during pubertal cell development in male salmon (Verta et al., 2024). Galectins show cell and stage-specific expression during spermatogenesis in rats and mice and may contribute to germ-cell development and testicular immune regulation (Dettin et al., 2003; Khorsandi & Orazizadeh, 2011; Pérez et al., 2015). Overall, coordinated regulation by *vgll3* and *six6* may help shape early developmental programs that influence maturation timing. We hypothesize that similar coordinated regulatory effects may appear in *_vgll3_*EE*_six6_*EE individuals at earlier developmental time points before the onset of maturation.

Across gonad tissues tested in this study, the double-locus comparisons (Δmix) consistently accounted for approximately half of all DE genes, with many genes showing expression differences only when the genotypes at both loci differed. These differences may reflect unequal or opposing effects of the two loci, as well as potential genotype-dependent interactions. Such pattern was especially distinct in immature testis, where Δmix-associated genes were enriched for functions such as syntaxin binding and ligand-gated ion channel activity. In mice, syntaxin-binding proteins are essential for the maintenance of Sertoli-germline interactions (Wu et al., 2022). In salmon, *vgll3* is differentially regulated in Sertoli cells during puberty, whereas *six6* has been proposed to influence maturation through developmental and HPG axis regulation (Kjærner-Semb et al., 2018; Kurko et al., 2020; Verta et al., 2020). Thus, the combination of *vgll3*-associated changes in Sertoli-cell state and *six6*-associated developmental signaling could modify membrane-mediated communication between testicular cells.

### Alternative splicing represents an additional regulatory layer

Effects on complex traits can be driven by process other than gene expression such as splicing (Y. I. Li et al., 2016; Mostafavi et al., 2023). Alternative splicing represents a key regulatory mechanism that can generate functional diversity independently of gene-level expression changes relevant for evolution (Verta & Jacobs, 2022). Our results indicate that alternative splicing contributes to the genotype-dependent effects of large-effect loci on age at maturity by modulating isoform expression in gonad tissues. These findings indicate that RNA splicing should be a focal point in future work on connecting genetic variation to complex traits (Y. I. Li et al., 2016).

We found that differentially spliced genes were generally not differentially expressed it the same comparison, indicating that genetic effects were largely independent for alternative splicing and transcript abundance. The limited overlap supports that splicing and expression affect partly different biological pathways, probably due to being independently regulated (Jacobs & Elmer, 2021; Y. I. Li et al., 2016). Immature ovary exhibited extensive splicing variation despite relatively limited differential gene expression. This suggests that post-transcriptional regulation may play a particularly important role in ovarian development and physiology, consistent with growing evidence that alternative splicing represents a major regulatory layer in ovarian function (Alsamaraee et al., 2026; Lin et al., 2022; Y. Wang et al., 2025).

### Large-effect loci genotypes control maturation age through modular regulatory programs

Differential expression and splicing analyses identify individual gene and lncRNA associated with genotype but provide limited information about how these genes and lncRNAs are organized into coordinated regulation programs. Thus, we applied co-expression analysis to investigate whether the effects associated with *vgll3* and *six6* extended to groups of genes with correlated expression and shared biological functions. The broader influence of *six6* was also apparent in co-expression network, as most genotype-associated modules were linked to *six6*, particularly to its late-maturation genotype. In immature testis, *six6*-associated modules were enriched for functions including ion transport, actin filament organization, and ligand-gated ion channel activity. These processes have established roles in spermatogenesis and testicular function, where ion-channel signaling regulates germ-cell development and sperm maturation (Delgado-Bermúdez et al., 2025; H. Wang et al., 2021), while dynamic actin remodeling is required for Sertoli–germ cell interactions, germ-cell transport, and spermiogenesis (Cheng & Mruk, 2011; Qian et al., 2014).

Although WGCNA identifies co-expression modules, it does not establish the direction of the relationships among their members. Thus, we inferred GRNs to predict TF-to-target relationships and identify candidate regulators within genotype-specific gene regulatory networks. Most candidate regulators were specific to a particular genotype, tissue, and maturation stage. Such context specificity is a common feature of regulatory networks as TF activity and target selection depend on the cellular environment, including the availability of cofactors and accessible regulatory elements (Sonawane et al., 2017). Context dependence may have important evolutionary implications, as modular regulation allows loci to influence particular developmental processes while minimizing unintended effects on unrelated traits, thereby reducing the costs associated with pleiotropy (Wagner & Zhang, 2011). The distinct biological functions associated with *vgll3* and *six6* further support this interpretation, for example, genotype-associated functions and regulatory targets implicate diverse pathways related to cytoskeletal organization, hormone signaling, translation, MAPK signaling, and spermatogenesis. Rather than converging on a single downstream pathway, the two loci appear to influence maturation through partially independent regulatory programs that become coordinated only in specific developmental contexts.

Several candidate regulators appeared across tissues within networks associated with the same locus and genotype, including *znf385b* in the *vgll3*-LL networks, *runx3* in the *vgll3*-EE networks, and *oxr1* in the *six6*-LL networks. RUNX1/3 proteins have been shown to interact with TEAD-containing transcriptional complexes, where they can either repress TEAD–YAP oncogenic activity or form cooperative complexes with *VGLL3*–TEAD to regulate immune checkpoint gene expression (Qiao et al., 2016; Wijdeven et al., 2022). Recent single-cell analyses of chicken gonadal development identified *ZNF385B* as a candidate regulator of Sertoli-cell fate commitment and also highlighted *TEAD*-family activity during gonadal differentiation (J. Li et al., 2024), suggesting that *znf385b* may participate in developmental pathways related to the *TEAD*-dependent regulatory programs associated with *VGLL3*. These findings suggest that *znf385b* and *runx3* may contribute to developmental pathways related to the TEAD-dependent regulatory programs associated with *VGLL3*.

The co-expression modules and GRNs also provided a value of exploring the potential functions of lncRNAs, which are difficult to infer directly from sequence. Because our networks included both protein-coding genes and lncRNAs, lncRNAs assigned to genotype-associated modules or connected to genes with known functions become candidates for involvement in the same biological processes (Guo et al., 2013). This ‘guilt-by-association’ approach generates testable hypotheses about the contribution of lncRNAs to genotype-dependent gonadal development, although their regulatory roles require experimental validation.

Duplicated TFs added a further layer of context dependence to these regulatory networks. The salmonid whole-genome duplication was followed by the retention of approximately half of the duplicated genes, and dosage constraints have shaped the expression of many retained ohnologs across tissues (Gillard et al., 2021; Lien et al., 2016). Ohnolog pairs frequently evolve asymmetrically, with one copy preserving an ancestral-like expression pattern while the other gains or loses expression in particular tissues (Sandve et al., 2018). Consistent with such regulatory divergence, we found the two copies of *zic3* were associated with different genotype and tissue contexts, with one identified as a *six6*-LL-specific regulator in immature testis whereas the other was identified as a *vgll3*-EE-specific regulator in mature testis. This pattern indicates regulatory specialization following gene duplication, although functional experiments is needed to establish subfunctionalization (Force et al., 1999; Higgins et al., 2025; Holub et al., 2024; Sandve et al., 2018). In contrast, the two copies of *rap1b* displayed coordinated regulatory patterns, both acting as genotype-specific hubs in *vgll3*-LL immature testis, suggesting retention of shared functions and possibly dosage balance (Singh & Hannenhalli, 2008). Function divergence can occur following the duplication of existing TFs and the subsequent repurposing of these new paralogs, thus increasing the complexity and flexibility of the regulatory landscape (W.-H. Li et al., 2005; Otto & Yong, 2002; Sandve et al., 2018; Warren et al., 2014).

### Extensive linkage disequilibrium suggests haplotype-level effect and candidate genes beyond large-effect loci

RNA-seq can provide both transcriptomic and expressed-variant information, allowing genetic variation to be compared with gene expression in the same individuals (Jehl et al., 2021). Using RNA-seq derived SNPs, we identified extensive linkage disequilibrium across chromosomes 9 and 25, indicating that both *vgll3* and *six6* occur within large haplotypic regions. Such extensive LD is expected under a full-sib family design because large parental haplotypes are inherited intact and recombination has had limited opportunity to break them into independent loci (Wientjes et al., 2013). Although SNP detection from RNA-seq has limitations, including incomplete genome coverage and the potential influence of RNA editing (Jehl et al., 2021), these technical constraints do not alter the conclusion that strong LD across these chromosomes is expected under the current experimental design.

The enrichment of DE and DS genes on chromosomes 9 and 25 suggests that the molecular effects associated with *vgll3* and *six6* extend beyond the focal GWAS variants. Approximately one quarter of chromosome-enriched DE genes and nearly half of chromosome-enriched DS genes were located within regions of high LD with the focal loci, which suggests that linked variants may contribute more strongly to transcript structure than to transcript abundance.

The extensive LD also raises the possibility that the large phenotypic effects attributed to *vgll3* and *six6* reflect the combined influence of multiple linked variants inherited together rather than a single causal mutation. Similar ideas have been proposed for the large-effect *eda* region in sticklebacks, where tightly linked beneficial variants can behave as a single large-effect allele when recombination has not yet broken apart the underlying haplotype (Schluter et al., 2021). Moreover, previous study has found correlated expression among nearby genes surrounding *vgll3* and *six6* in unrelated individuals (Kurko et al., 2020), suggesting that coordinated local regulation is not restricted to the full-sib family studied here.

Several genes identified as candidates in GWAS of age at maturity (Barson et al., 2015; Pritchard et al., 2018; Sinclair-Waters et al., 2020) also showed expression or splicing difference associated with *vgll3* or *six6* in both testis and ovary. On chromosome 9, *pigg* and *tmem120a* were associated with *six6* genotype. *PIGG* gene, a component of the GPI-anchor biosynthesis pathway, has been found to be located within a human deletion that is associated with meiotic defects and spermatogenic arrest (Yao et al., 2014), while disruption of another GPI-anchor biosynthesis gene, Pig-a, causes female infertility in mice (Alfieri et al., 2003). As for *tmem120a*, although its role in vertebrate gonadal maturation remains unknown, it represents a potential candidate because its *C. elegans* ortholog is involved in germline formation and oogenesis and may connect lipid metabolism with reproductive signaling (Bai & Golden, 2024). One interesting candidate gene on chromosome 25 is *dnajc15* (a.k.a. *MCJ*), which is located 161 kb downstream of the *vgll3* SNP and has been identified within candidate haploblocks containing *vgll3* (Ayllon et al., 2015; Barson et al., 2015; Pritchard et al., 2018) and recently also been found associated with early maturation in domesticated Lochy strain of Atlantic salmon (Rivera et al., 2026). DNAJC15 is important for male fertility through its roles in mitochondrial function and autophagy during spermiogenesis (D. Chen et al., 2025), and has been proposed as candidate gene in human disorder of sex development (White et al., 2011). Moreover, *DNAJC15* expression is reduced in human and mouse adipose tissue during obesity (Cicuéndez et al., 2025), In our data, *dnajc15* expressed lower in *vgll3*-EE immature testis and ovary, which tend to mature earlier and show faster adipogenesis.

### Limitations and future directions

There were three limitations in this study: first, the single-family design limits separation of focal locus effects from family-specific haplotypes and prevents assessment of how the inferred architecture is expressed across genetic backgrounds. Second, bulk gonadal transcriptomes combine changes in regulation with changes in cell composition. Third, sampling after individuals had entered different maturation states limits inference about molecular events that preceded the phenotype. Future studies need to include multiple families and populations, sampling before visible divergence in maturation, and factorial tests of locus integrations are needed to evaluate epistasis. Single-cell transcriptomics, chromatin accessibility profiling, and experimental perturbations of candidate regulators could then identify the relevant cell types and distinguish regulatory causes from downstream responses.

## Acknowledgements

We thank Jaakko Erkinaro and the Natural Resources Institute, Finland (Luke) for access to broodstock material. We thank all the people for taking care of the fish in Viikki and Lammi. We thank FIMM Genomics unit for providing sequencing and CSC – IT Center for Science, Finland, for computational resources. We thank Nikolai Piavchenko and Ehsan Ahi for fish sampling. We thank Annukka Ruokolainen, Iikki Donner and Mikaela Hukkanen for RNA extraction. We thank Dimitri Meistermann and Patrick Heidbreder for useful discussions.

Disclaimer of AI use: ChatGPT (GPT-5) was used to assist with language editing and the troubleshooting of Bash and R code. All outputs were critically reviewed and verified by the authors, who take full responsibility for the manuscript and its analyses.

## Funding

This research was funded by Academy of Finland (grant numbers 314254, 314255, 327255 and 342851), the University of Helsinki, and the European Research Council under the European Articles Union’s Horizon 2020 and Horizon Europe research and innovation programs (grant no. 742312 and 101054307), by the European Union under the Marie Sklodowska-Curie grant agreement no 10110362 (to J.-P.V.), and the China Scholarship Council (grant no. 202208530004 to X.-D.H.). Views and opinions expressed are however those of the author(s) only and do not necessarily reflect those of the European Union or the European Research Executive Agency. Neither the European Union nor the granting authority can be held responsible for them.

## Contributions

Conceptualization C.R.P., J.-P.V., X.-D.H., Formal analysis X.-D.H., Methodology X.-D.H., J.-P.V., C.R.P., M.F., Investigation X-D.H., J.-P.V., C.R.P., Resources C.R.P., J.-P.V., Supervision C.R.P., J.-P.V., Funding acquisition: C.R.P., J.-P.V., X.-D.H., Visualization: X.-D.H., Writing – original draft X-D.H., Writing – review & editing X.-D.H., J.-P.V., C.R.P., M.F.

## Data availability

Sequence data are publicly available in EMBL-EBI European Nucleotide Archive (ENA; https://www.ebi.ac.uk/ena/) under project number PRJEB86880.

Supplementary tables and supplementary figures are available in Zenodo repository (DOI: 10.5281/zenodo.21875846.)

